# The loss of neutrophils leads to cognitive impairment in female mice after stroke

**DOI:** 10.64898/2026.12.07.771938

**Authors:** Matthew Kays, Victoria Smith, Nurullah Sati, Aminata P Coulibaly

## Abstract

Neutrophils are classically considered primary drivers of secondary injury after ischemic stroke. Prior research using males showed that depleting neutrophils or inhibiting their function leads to improved recovery after stroke. It is unclear if the same is true for females. The goal of this project was to elucidate the role neutrophils play in stroke recovery, with an emphasis potential sex differences. To address this goal, a diphtheria toxin-mediated cell depletion paradigm was used to deplete neutrophils before stroke surgery. Post-injury, mice were assessed for survival, motor recovery using general and focal Clark’s score, cognitive performance using the visual discrimination (VD) task, and histologically to assess tissue damage and neutrophil infiltration. Results show no effect of neutrophil depletion on stroke survival in either sex. Neutrophil depletion impaired motor recovery in both male and female mice, with recovery at 7 days post injury in neutrophil intact mice. In male mice, neutrophil depletion had no effect on cognitive performance when compared to injured neutrophil intact males. On the other hand, in female mice neutrophil depletion led to cognitive impairment, which is absent in injured neutrophil intact females. For both male and female mice the cognitive impairment after neutrophil depletion persist to 18 weeks post injury. Histological assessment shows that neutrophil infiltration positively correlated with cellular debris in the brains of male mice but not females. Neuronal death and infarct size decreased by 7 days in the female brain but not males. Flow cytometry analysis showed that brain-infiltrating neutrophils upregulated markers of activation and primary degranulation in male mice, while in female mice more immature cell profile were observed. Altogether, these data show that the role neutrophils play in the brain after ischemic stroke is sex dependent.

## INTRODUCTION

Despite a decline in the rate of stroke incidence since 1990, stroke continues to be a major contributor to death and disability worldwide^1^. Ischemic stroke, the occlusion of a cerebral blood vessel, accounts for 63.9% of all stroke incidents worldwide^1^. Prior research showed that young women recover better from stroke compared to age-matched men. Premenopausal women experience fewer acute ischemic strokes, with decreased mortality from stroke, and are less likely to be discharged to long-term care facilities for extra support compared to age-matched men^2–4^. In rodents, young females display smaller infarct volumes and decreased neurological deficits compared to young males^5,6^. While estrogen is indicated to be neuroprotective and thought to drive the sex difference in stroke recovery, it has been shown to be neurotoxic in aged female mice indicating that estrogen alone does not explain this phenomenon^7^.

The first peripheral immune cell to infiltrate the brain after ischemic stroke is neutrophils^8^. Under certain conditions, neutrophil activity is cytotoxic to neurons after stroke. Neutrophils have been characterized as primary drivers of neuroinflammation through the release of pro-inflammatory cytokines and cytotoxic molecules including reactive oxygen species (ROS) and neutrophil extracellular traps (NETs)^9–12^. Several studies targeting neutrophils, through depletion or inhibition, showed improvement in stroke outcomes^12–16^. Depletion of neutrophils using an anti-Ly6G antibody decreased infarct volume, neurological deficits, blood brain barrier breakdown, and enhanced neovascularization^12,17^. Administration of an antibody against VLA4, an integrin that allows neutrophils to bind the endothelium and invade tissue, to mice after stroke inhibited neutrophil migration to the brain, decreased infarct volume, and improved motor function^15^. However, approximately 90% of studies investigating the contribution of neutrophils to stroke recovery excluded female mice while the rest do not stratify their results by sex.

Our lab and others have documented a sex difference in neutrophil function. Neutrophils isolated from women have upregulated interferon signaling, while those from men have higher mitochondrial metabolism^18^. In our lab, we showed a sex difference in neutrophil metabolism and that the regulation of neutrophil function by sex hormones is dependent on activation state in male mice but independent of it in female mice^19^. We have shown that neutrophils from young female mice (here on referred to as “female neutrophils’’) have impaired clearance of pathogenic amyloid compared to age-matched males^20^. In both mice and people, under normal conditions, female neutrophils have higher phagocytic activity while those from males release higher levels of NETs and ROS^21–24^. In acute injury of rodents, males have higher neutrophil infiltration^25,26^. These sex differences in neutrophil function demonstrate a need to understand if those differences play a role in the sex differences observed in stroke recovery.

The goal of this project was to elucidate the role neutrophils play in stroke recovery, with an emphasis on potential sex differences. This study shows that depletion of neutrophils has no effect on stroke survival in either sex. Neutrophil depletion significantly delayed motor recovery in both sexes. In control (neutrophil intact) mice, male mice showed cognitive impairment after stroke, while female mice do not. After neutrophil depletion, female mice acquire a cognitive impairment, with no effect on male cognitive recovery. Histological characterization showed a significant decrease in neuronal death and infarct size in control female mice by 7 days post-stroke while males did not. Neutrophil depletion increased neuronal death at 18 weeks post-stroke in female mice. Finally, in the control female mouse, more immature neutrophil infiltrated the injured brain, while those in control male mice showed an inflammatory phenotype. These results show that while neutrophils may be detrimental to stroke recovery in male mice, they are beneficial to recovery in females.

## METHODS

### Mice

Wildtype (C57Bl6/J) mice were generated in house or purchased from Jackson Laboratory. iDTRff (Cby.B6-Gt(ROSA)26Sortm1(HBEGF)Awai/J: JAX #008040) and S100A8-cre (B6.Cg-Tg(S100A8-cre,-EGFP)1Ilw/J: JAX #021614) mice used to generate the iDTRffxS100A8 mice. For *neutrophil depletion*, iDTRffxS100A8 mice were intraperitoneally injected with 1-2µg of the diphtheria toxin (DTX; Sigma-Aldrich, D0564) 24 hours before surgery^27,28^. Young mice (3-6 months of age) of both sexes were used for all experiments. Mice were housed under normal conditions, a 12:12 hour light dark, and had access to food and water *ad libidum*. All animal procedures were approved by West Virginia University Institutional Animal Care and Use Committee.

### Stroke surgery

The unilateral transient middle cerebral artery occlusion (MCAO) model was used as the murine stroke model^29^. Mice were first anesthetized with isoflurane. The neck was opened to expose the carotid arteries. The external carotid artery was ligated, and a small incision made. A 0.21mm filament was inserted into the middle cerebral artery via the external carotid artery. The filament was removed after 45 minutes to allow reperfusion. Sham surgery consisted of exposing the carotid arteries but no occluder was inserted.

### Flow cytometry

#### Bone marrow and blood

Bone marrow was flushed with RPMI+EDTA from the tibia and femur using an insulin syringe. Blood was collected from the left ventricle using a 0.3mL insulin syringe containing 50uL of RPMI+EDTA after euthanasia. Red blood cell lysis was performed on blood samples using ammonium-chloride-potassium (ACK) buffer (ThermoFisher, A1049201). The cell number in samples was determined using a Countess II Automated Cell Counter (ThermoFisher). Blood and bone marrow samples were incubated with a 1:100 dilution of Fc block (BioLegend, 156603) followed by incubation in primary antibody cocktail containing the following antibodies at a 1:500 dilution: anti-CD45 (BioLegend, 157211), anti-Ly6G (BioLegend, 127607), anti-CD115 (BioLegend, 135517), and Live/Dead (ThermoFisher, L34960). Samples were then analyzed on a LSRFortessa. Gating and quantification were performed on the FlowJo software (Supp Fig1).

#### Brain

Mice were euthanized with isoflurane and transcardially perfused with 1x phosphate buffer saline (PBS) solution. Brains were collected and minced with a straight-edge razor in cold 1xPBS and digested in buffer containing 0.2% DNase and 1% collagenase in Hanks’ balanced salt solution (HBSS) buffer without calcium. Samples were filtered through a 70µm cell filter and centrifuged to generate a single cell suspension. Single cell suspensions were resuspended in a 40% isotonic percoll solution and centrifuged down at 650xg for 25 minutes with no brakes. Cell pellets were resuspended in FACS buffer. Neutrophils were isolated from each sample using the negative selection MojoSort kit (BioLegend, 480058) according to manufacturer’s protocol. Flow cytometry was then used to characterize the heterogeneity in the neutrophil population as described above using the following antibodies: anti-CD45 (BioLegend, 103151), anti-Ly6G (BioLegend, 127605), anti-CD11b (BioLegend, 101222), anti-CD62L (BioLegend, 104449), anti-CD63 (BioLegend, 143909), anti-CXCR4 (BioLegend, 146511), anti-Ly6C (BioLegend, 128033), anti-cKit (BioLegend, 105811), and Live/Dead (ThermoFisher, L34960). CD11b, CD62L, and Ly6C indicate neutrophil activation^30–34^, CD63 is a marker of primary granule release^35^, CXCR4 is a marker of aging^36^, and c-Kit is a marker of immaturity^37^.

### Immunohistochemistry staining

Mice were transcardially perfused with 1xPBS and then with 4% paraformaldehyde. The brain was removed and post-fixed in 4% paraformaldehyde for 1 week. Brains were then coronally sectioned with a vibratome at 50µm intervals. Free floating brain sections were selected, incubated in blocking buffer containing 5% normal goat serum and 0.1% Triton X in 1xPBS and stained with a primary antibody cocktail containing 1:500 dilutions of the following antibodies rat anti-Ly6B (ThermoFisher, MA5-16541), rabbit anti-Fractin (Millipore, AB3150), and chicken anti-GFAP (ThermoFisher, PA110004) overnight at 4°C. Sections were rinsed in 1xPBS and stained with a secondary antibodies cocktail (ThermoFisher) at a 1:500 dilution for 2 hours at room temperature. Sections were then mounted using Fluoromount-G mounting medium (ThermoFisher, 00-4958-02). For analysis, confocal Z-stacks images were generated of the ipsilateral cortex on a Nikon A1R/SIM confocal microscope, and widefield images generated using the Olympus VS120 Slide Scanner.

### Quantification using IMARIS

IMARIS software (Oxford Instruments, V11.1) was used to assess neutrophil infiltration (Ly6B), cellular debris (Fractin), core size (glial scar using GFAP). To assess neutrophil infiltration and cellular debris in the injury core, z-stacks images of the ipsilateral striatum were imported into IMARIS, and surface analysis tool used to create 3D renderings of positive stains based on absolute intensity thresholding. The number of Ly6B+ surfaces were recorded as the number of neutrophils infiltrating the striatum. The mean area of the Fractin+ surfaces was used to assess cellular debris. For assessment of infarct area based on the glial scar, widefield images were imported into IMARIS, and the free hand tracing tool used to trace the area delineated by GFAP staining. Infarct area was normalized to area of the ipsilateral hemisphere to generate a percent infarct number for each mouse.

### FluoroJade C (FJC) staining

Free floating brain, sections selected every 500um between plates 15-60 (10 sections total) based on the Allen Mouse Brain Atlas (Paxinos & Franklin, 2019), were mounted on gelatin-coated glass slides. FJC histochemistry was performed as previously described^38^. Briefly, slides were washed in baths of 1% sodium hydroxide (Fisher Scientific, M1064621000) followed by tissue rehydration using a series of ethanol washes (100% to 70%). The slides were rinsed in a 0.06% potassium permanganate (Millipore Sigma, 223468) then distilled water, followed by incubation in 0.0001% FJC staining solution (Fisher Scientific, AA39745AE). Slides were rinsed in distilled water, dried, then dehydrated before rinsing in xylene (Fisher Scientific, X3P1GAL), and coverslipped using DPX mounting medium (Fisher Scientific 50-980-370). Widefield images of each FJC stained section were obtained using the Olympus VS120 Slide Scanner.

### Quantification using NeuroInfo

FJC widefield images were imported into the Neuroinfo (MBF Biosceince, v2024.1.3) software for anatomical alignment, reconstruction, and quantification. Images were organized anterior to posterior, anatomically aligned and mapped to the Allen brain atlas using midline structures. 3D reconstruction was generated for each brain, and cell detection tool used to identify and quantify FJC-positive cells in each brain region. Individual brain regions were consolidated into larger functional categories such as motor, sensory, limbic, striatal, thalamic, hypothalamic, and brainstem regions. To evaluate differences in neuron damage relative to stroke location, FJC cell counts were further categorized by hemisphere as ipsilateral or contralateral to the induced stroke.

### Behavioral analysis

#### Clark’s score

Mice were assessed for the general and focal Clark’s score as previously described^39^ at 1 day, 1 week, and 18 weeks post-surgery. The general Clark’s score evaluates hair, ears, eyes, posture, spontaneous and epileptic activity. The focal Clark’s score evaluates body symmetry, gait, climbing ability (assessed on wire cage held at 45° angle), circling behavior (while walking on the bench), front limb symmetry, compulsory circling (while suspended by tail), and whisker response to an unseen light touch.

#### Visual discrimination task

Mice were trained on the visual pairwise discrimination (VD) task as previously described^40,41^. Briefly, Mice were food restricted, and their weight was monitored weekly to ensure they did not lose more than 10% of their original weight during training. Mice were then habituated to the operant chamber for one week and trained to perform the task for 2-5 weeks. Mice that correctly performed the task (80% correct choice) on two consecutive days were assigned to either control or treatment groups. Mice underwent a maintenance phase, for 3 weeks, which consisted of weekly VD testing. After the maintenance phase, mice received an intraperitoneal injection of saline or diphtheria toxin (DTX). 24 hours after injection the mice underwent the MCAO surgery or a sham surgery as described above. 1 week after surgery, daily VD assessment was conducted on 5 consecutive days to assess acute cognitive recovery. At 2 weeks post recovery, mice were assessed weekly with the VD task until 18 weeks post-surgery to assess long-term cognitive recovery. At 18 weeks post-surgery, mice were euthanized and brains collected for histology. For quantification, the percent of correct trials post-surgery is subtracted from the average percent correct during the maintenance phase. To generate a learning score, the average score of a mouse during the late stage of recovery (week 8 to 18) was subtracted from their average score during the early stage (week 2 to week 8). Early and late stages were based on when sham mice showed improved performance on the VD task.

### Statistical analysis

All statistical analyses were performed on GraphPad Prism 11. For survival, a Kaplan-Meier simple survival analysis was performed. For the Clark’s score, two-way ANOVA was performed. For the VD task, two-way ANOVA was performed on the difference in percent correct to compare groups during the acute (days 7-11) and long-term (weeks 2-18) phases of recovery. One-way ANOVA was used to compare learning score across groups, number of FJC+ cells in the whole cerebrum across time, number of infiltrating neutrophils across time, and the extent of cellular debris across time. Post hoc analysis was only performed when the ANOVA was significant. Unpaired t-test was used to compare the difference in percent correct at day 11 post-surgery across sexes and to compare the neutrophil population in the brain across sexes.

## RESULTS

### Neutrophil depletion impairs motor recovery in both sexes with no effect on stroke survival

To deplete neutrophils from mice, the diphtheria toxin (DTX) mediated cell depletion method was used. The generated iDTRffxS100A8-cre mice express the DTX receptor on cells expressing S100A8, an intracellular calcium sensor specific to neutrophils. S100A8 is primarily expressed on bone marrow and blood neutrophil (Supp Fig1). Flow cytometry analysis also showed that one injection of DTX led to full neutrophil depletion 1-day post-injection, with a partial reconstitution at 3 days in both the blood and bone marrow of the iDTRffxS100A8-cre mouse (Supp Fig1). Neutrophil depletion was further validated using side scatter hi (SSChi) population in the blood and bone marrow after DTX injection (Supp Fig1). Because a small subset of CC115 myeloid cells expresses S100A8, this population was assessed after DTX injection. DTX injection did not significantly affect the CD115+ population (Supp Fig1) in this model.

Next, the effect of neutrophils depletion on stroke recovery was assessed in both sexes (Figure 1A). Neutrophil depletion had no effect on the survival of male (Figure 1B) or female mice (Figure 1C). In both sexes, MCAO surgery led to motor impairment on the general Clark’s score at 1 day which significantly improved by 18 weeks (Figure 1D). Neutrophil depletion had no effect on this pattern (Figure 1D). Similar to the general Clark’s score, MCAO mice showed impaired motor recovery in the focal Clark assessment at 1 day after surgery, which improved significantly at 7 days (Figure 1E). This recovery was maintained to 18 weeks post-surgery (Figure 1E). Neutrophil depletion abolished the recovery observed in the focal Clark’s score from 1 to 7 days in neutrophil intact mice. There was however a significant recovery in the focal Clark score from 7 days to 18 weeks in neutrophil depleted mice, suggesting a potential delay in recovery (Figure 1E). These results suggest that neutrophils may play a role in motor recovery post-stroke.

**Figure 1:**
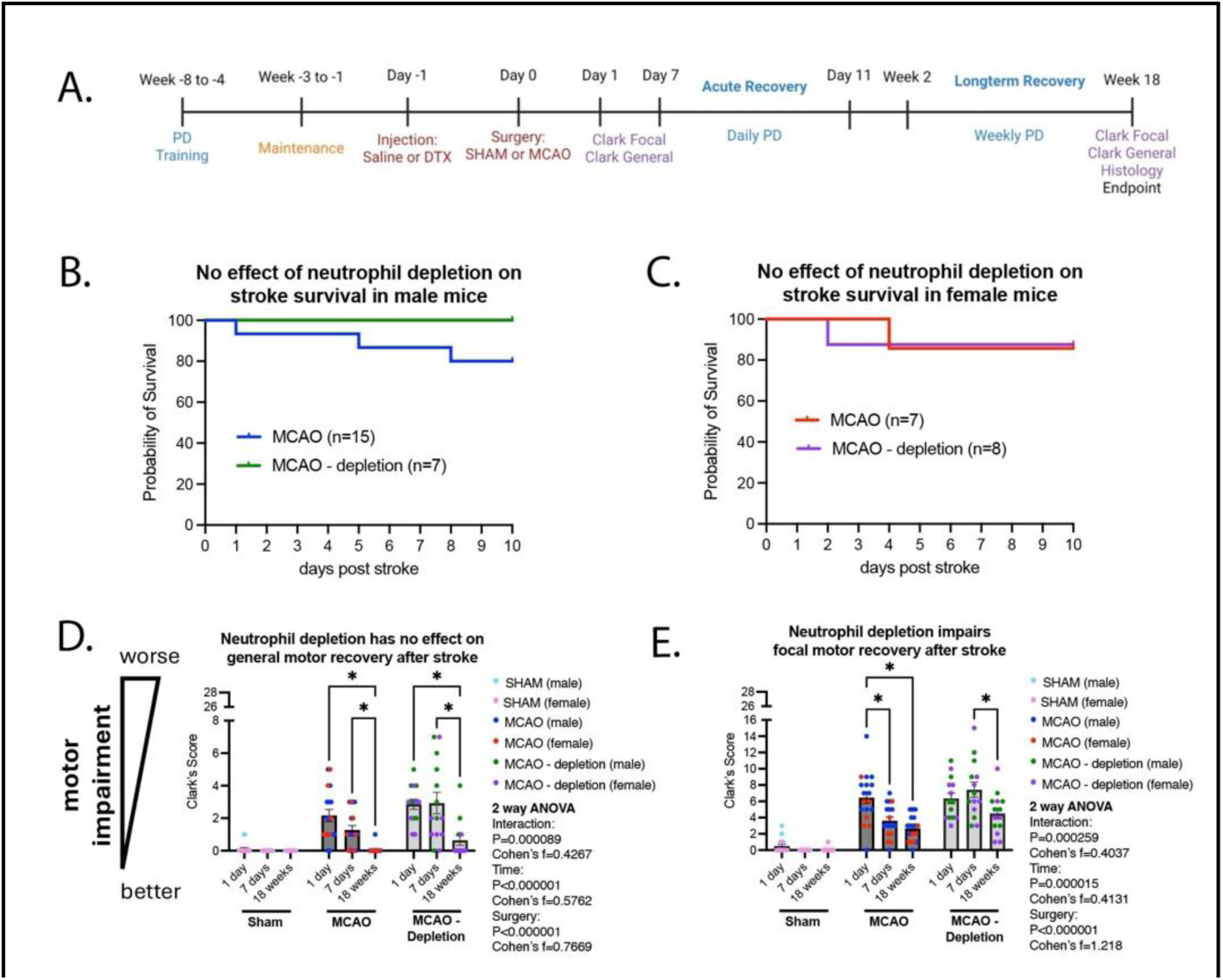
Neutrophil depletion has no effect on survival but impairs motor recovery in both sexes after MCAO surgery. (A) Timeline of neutrophil depletion, surgery, and behavior assessment. (B) Proportion of mice that were found alive at days 1-10 after MCAO surgery in males and (C) females with or without their neutrophils. (D) Assessment of general and (E) focal Clark’s score in neutrophil intact or depleted mice at 1 day, 7 days, and 18 weeks after a MCAO or sham surgery. Data displayed as the mean ± SEM. Each dot is a single mouse. *, P<0.05. VD=visual discrimination.

### Neutrophil depletion impairs cognitive recovery in female mice and learning in male mice

To assess how neutrophils impact cognitive impairment after stroke, the cognitive function of mice with or without their neutrophils after stroke surgery was examined using the visual pairwise discrimination (VD) task, which has been previously validated in the MCAO model^41–43^. Male mice that receive MCAO surgery performed significantly worse than sham males on the VD task (Figure 2A). Neutrophil depleted males also performed significantly worse than sham but are not different from control MCAO males (Figure 2A). Female mice (neutrophil intact) that received MCAO surgery did not perform differently from sham females on the VD task (Figure 2B) and performed better than male mice at day 11 post MCAO (Figure 2C). Neutrophil depleted female mice performed significantly worse on the VD task than control MCAO females (Figure 2B) and were comparable to neutrophil depleted males at day 11 post MCAO (Figure 2D). Control experiments showed that DTX alone (injected in iDTRff mice) had no effect on performance in the VD task in both sexes (Supp Fig2). Most studies investigating stroke focus on early phases of the injury. Here, the long-term effect of stroke was assessed using the VD task from weeks 2-18 post-surgery. Male mice with MCAO surgery had worse performance on the VD task during this period, as did the neutrophil depleted male mice (Figure 2E). Female mice with MCAO showed no impairment in long-term recovery (Figure 2F). However, neutrophil depleted females perform significantly worse than sham during this period (Figure 2F).

**Figure 2:**
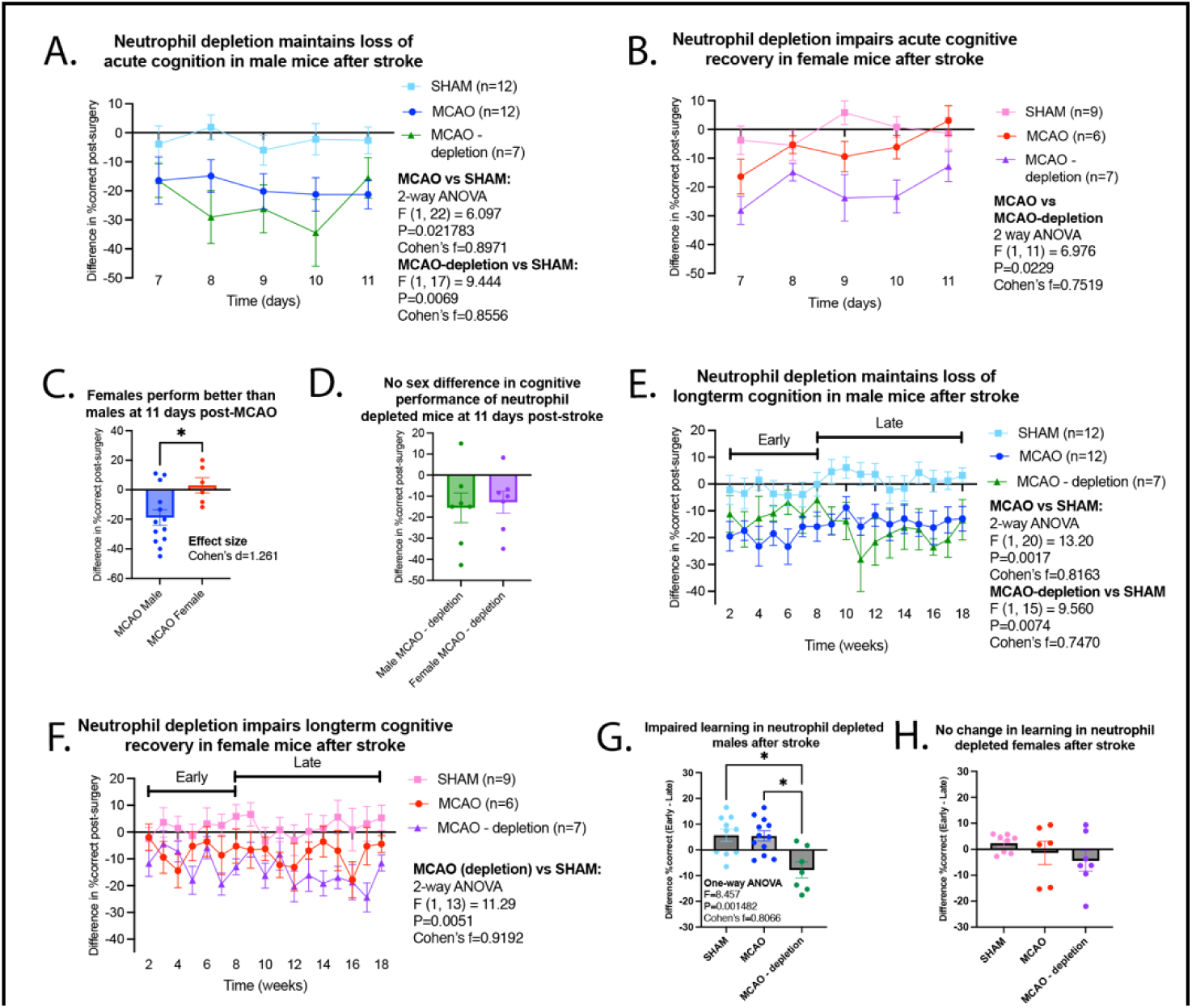
Deficit in cognitive recovery in female mice and learning ability in male mice that lack neutrophils after MCAO surgery. (A) Daily performance on the VD task by male mice that received a sham surgery, MCAO surgery, or neutrophil depleted MCAO surgery at days 7-11 post-surgery. (B) Performance on the VD task by female mice. (C) Comparison of performance on VD task between the sexes on day 11 post-MCAO in neutrophil intact and (D) neutrophil depleted mice. (E) Weekly performance on the VD task by male mice and (F) female mice from week 2 to week 18 post-surgery. Bars represent early (week 2-8) and late (week 9 to 18) phases of long-term recovery. (G) Learning score of male mice and (H) female mice with or without neutrophils. Data displayed as the mean ± SEM. Each dot is a single mouse. *, P<0.05. VD=visual discrimination.

To determine if neutrophil depletion has an impact on learning in the VD task, the difference between the average performance in the late and early stages of long-term recovery was calculated. Male mice that received MCAO surgery had a similar learning score as those with sham surgeries (Figure 2G). Neutrophils depleted male mice showed a significant decrease in the learning score when compared to controls (sham and neutrophil intact MCAO) (Figure 2G). In female mice, neither MCAO nor neutrophil depletion influenced the learning score (Figure 2H). Altogether, neutrophils are critical for cognitive recovery in female mice, and important for learning in male mice.

### Female mice show faster injury resolution in the brain after stroke

Since neutrophil depletion led to cognitive impairment after stroke in female mice, neuronal death/loss was assessed in the stroke brains using FluoroJade-C (FJC), a fluorescent dye that labels dying neurons^44^ (Figure 3A). In male mice, there was a significant decrease in the number of FJC+ cells by 18 weeks post-MCAO compared to earlier timepoints (Figure 3B). In female mice, the number of FJC+ neurons significantly decreased from 1 to 7 days post-MCAO, with a further significant decrease at 18 weeks post-MCAO (Figure 3C). Regional characterization of cell death showed no sex difference in the number of FJC+ neurons in any brain region at 1 or 3 days post-MCAO (Supp Fig 3). At 7 days post-MCAO, female mice had fewer FJC+ neurons in the striatum of female mice compared to males (Supp Fig 3). There was no sex difference in any region at 18 weeks post-MCAO (Supp Fig 3). The infarct area was characterized using the glial scar (GFAP+) as demonstrated in (Supp Fig 3). There was a significant decrease in % infarct area of the ipsilateral cortex from 3 days to 18 weeks in both sexes, and from 7 days to 18 weeks post-MCAO in male mice (Supp Fig 3). These data further support a faster recovery timeline in female mice after stroke.

**Figure 3:**
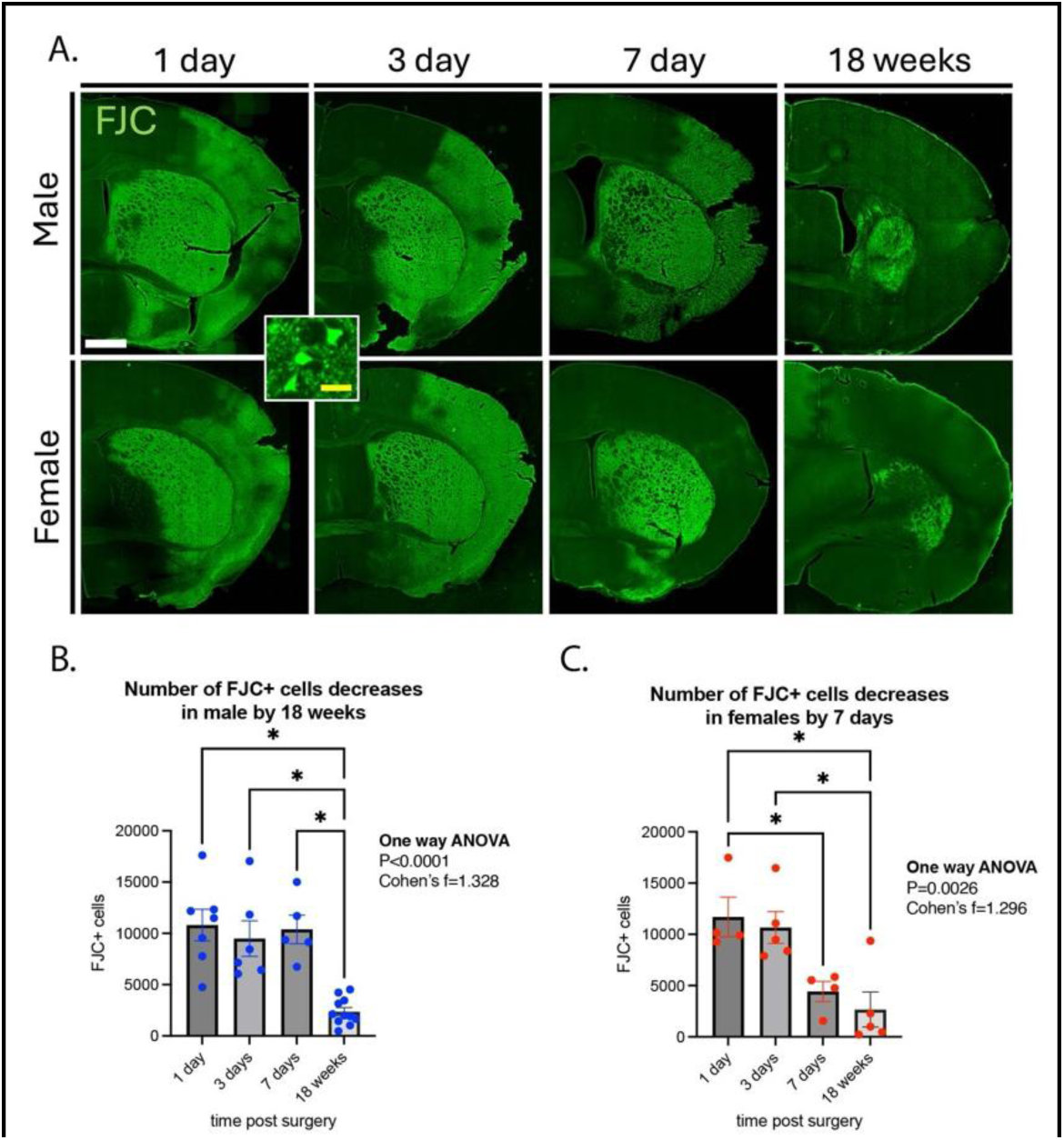
The number of dying neurons decreases earlier in female mice after stroke. (A) representative widefield micrographs of male and female coronal brain sections stained for FJC 1 day, 3 days, 7 days, and 18 weeks after MCAO surgery, scale bar = 1mm. Inset, example of positive FJC staining, scale bar = 10µm. (B) Quantification of the number of FJC+ neurons in the brain of male and (C) female mice. Data displayed as the mean ± SEM. Each dot is a single mouse. *, P<0.05. FJC=FluoroJade C.

### Neutrophil depletion impairs injury resolution in female mice after stroke

Since neutrophil depletion impaired cognitive recovery in female mice and impaired learning in male mice, neuronal death in the brain of both sexes 18 weeks post-stroke was examined. There was no effect of neutrophil depletion on the number of FJC+ neurons in either contralateral or ipsilateral hemispheres of male mice post-MCAO (Supp Fig 4). In female mice, neutrophil depletion resulted in a significant increase in FJC+ neurons of the ipsilateral hemisphere (Supp Fig 4). Regional analysis showed that this increase was driven by an increase in the number of FJC+ neurons in the limbic areas of the ipsilateral hemisphere (Supp Fig 4). Interestingly, neutrophil depletion increased FJC+ neurons in the limbic areas of the contralateral hemisphere in male mice (Supp Fig 4). Overall, neutrophil depletion led to increased neuronal death in the female brain after MCAO.

**Figure 4:**
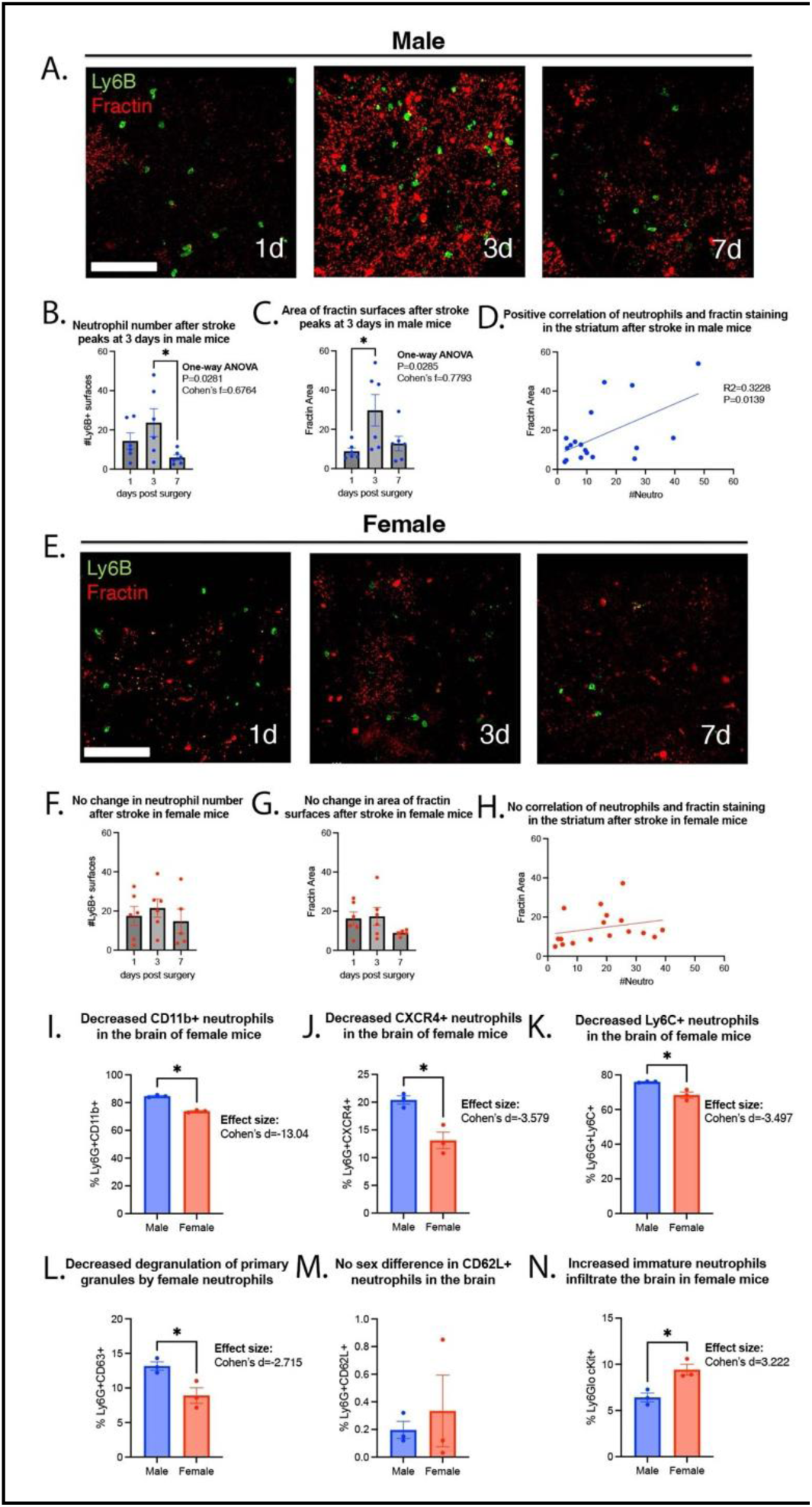
Neutrophils that infiltrate the brain of male mice exhibit a pro-inflammatory phenotype that correlates with markers of damage. (A) Representative confocal micrographs of the striatum in male mice stained for Ly6B (neutrophils) and Fractin (cellular debris) 1, 3, and 7 days after MCAO surgery, scale bar = 100µm. (B) Quantification of the number of Ly6B+ and (C) area of fractin+ in the striatum of male mice. (D) Regression analysis of the number of Ly6B+ and mean area of fractin+ in the striatum of male mice. (E) Representative confocal micrographs of the striatum in female mice stained for Ly6B and Fractin, scale bar = 100 µm. (F) Quantification of the number of Ly6B+ and (G) area of fractin+ in the striatum of female mice. (H) Regression analysis of the number of Ly6B+ and mean area of fractin+ in the striatum of female mice. (I) Flow cytometric analysis for the proportion Ly6G+ cells that are CD11b+, (J) CXCR4+, (K) Ly6C+, (L) CD63+, (M) CD62L, and (N) Ly6G^lo^ cKit+ cells in the brains of male and female mice 3 days after MCAO. Data displayed as mean ± SEM. Each dot is a single mouse. *, P<0.05.

### Neutrophils in male mice exhibit an activated phenotype that contributes to secondary injury from stroke

Since neutrophils seem important to stroke recovery in female mice, the relationship between neutrophil infiltration (Ly6B) and the accumulation of cellular debris (fractin) in the stroke brain was examined (Figure 4). The number of infiltrating neutrophils was highest at 3 days post-MCAO in the brains of male mice (Figure 4 A&B). The area of cell debris was also highest at 3 days post-MCAO (Figure 4C). A regression analysis showed a positive correlation between the number of neutrophils and cellular debris in the male brain (Figure 4D). In the brains of female mice, there was no change in the number of infiltrating neutrophils or the area of cellular debris across time (Figure 4F&G). Additionally, there was no correlation between these two factors in the female brain (Figure 4H). Collectively, these results suggest that neutrophils contribute to injury in male mice but not female mice.

To characterize infiltrating neutrophils after stroke, neutrophils were isolated from the MCAO brains and assessed using flow cytometry. Brain-infiltrating neutrophils in male mice had higher expression of CD11b, Ly6C, CD63, and CXCR4 when compared to those in female mice, suggesting a more activated profile (Figure 4I-L). Similar expressions of CD62L suggest that the same proportion of infiltrating neutrophils are derived from the blood (Figure 4M). In the brains of female mice, a greater subset of infiltrating neutrophils expressed markers of immaturity such as c-Kit and Ly6G^lo^ (Figure 4N). Together, these findings suggest that neutrophils infiltrating the brains of male mice exhibit an inflammatory phenotype^30–36^ that contributes to stroke injury, while those in female mice are pro-healing^37,45,46^.

## DISCUSSION

The results of this study suggest that neutrophils play a role in the sex differences observed in stroke recovery. Neutrophil depletion impaired motor recovery in both sexes, impaired learning in male mice, and led to cognitive deficits in female mice after MCAO. In these experiments, neutrophil depletion lasted for 3 days, however its effect on cognitive recovery were observed during the acute and chronic recovery period. This suggests that the activity of neutrophils in the brain after infiltration has lasting effects. These effects likely result from the phenotype of neutrophils that infiltrate the brain early post-stroke. The infiltration of activated neutrophils in male mice potentially establishes an inflammatory environment that contributes to secondary injury. The infiltration of immature neutrophils in female mice could be critical for initiating a healing phase that decreases neuronal death and improves functional outcomes. The mechanisms that mitigate the recruitment of different neutrophil phenotypes in males and females is yet to be determined.

In this study, neutrophil depletion had no impact on the cognitive performance of male mice on the VD task but delayed motor recovery and impaired learning. A recent study showed that the beneficial effect of neutrophil depletion with anti-Ly6G was age-dependent, where aged male mice showed decreased neurological deficit and improved motor function with no effect in young males^16^. Others showed neutrophil depletion or impairment of their function to be beneficial for stroke recovery in rodents^12–15^. This discrepancy could be a result of the methods used to target neutrophils and to assess cognition. Previous studies used anti-Ly6G antibodies to induce neutrophil depletion while this study used a DTX mediated depletion. Anti-Ly6G antibodies primarily target mature neutrophils, while the DTX paradigm also removes immature populations due to the broad expression of S100A8 on neutrophil subtypes^47^. Here, Clark’s motor assessment was used to assess motor impairment while others used the beam walking test^12^, rotarod test^14,15^, or hanging-wire test^14,15^. This is the first study to assess the effect of neutrophil depletion on cognitive impairment after stroke. More needs to be done to fully understand how neutrophils contribute to outcomes from CNS injury.

Few studies investigating neutrophil’s contribution to stroke recovery include female mice or segregate their data by sex. One study found that neutrophil depletion with an anti-Ly6G antibody before stroke led to increased motor impairment and neurological deficits with no effect on survival or infarction^16^. This study investigated aged female mice (21-22 months old) but did not include young female mice. In this manuscript, neutrophil depletion from young female mice before stroke impaired motor recovery, impaired cognitive recovery, and increased neuronal death in the brain at 18 weeks post-stroke. This data suggests that neutrophils are critical mediators of stroke recovery in female mice. It is possible that the contribution of neutrophils to stroke recovery in female mice is age-dependent, similar to that described in males.

Our lab and others have shown a sex difference in neutrophil function and metabolism. Neutrophils isolated from women show enhanced interferon signaling, while those from men have increased mitochondrial respiration^18^. Neutrophils from females show higher phagocytic activity while male neutrophils display higher metabolism, NETosis, oxidative burst, and infiltration of inflamed tissue^19,21–26^. The mechanisms behind the sex difference in neutrophil function remains unclear. However, analysis of neutrophils isolated from women (XX) and Klinefelter men (XXY) show no difference in interferon signaling, suggesting that chromosomal effect is minimal^18^. Our lab has recently shown that hormones play an important role in neutrophil function. For example, exposure to estradiol reduced mitochondrial metabolism of neutrophils isolated from males to the level of those isolated from females^18,19^. Estradiol inhibits neutrophil oxidative burst and promotes expression of anti-inflammatory mediators such as Arg1 and TGFβ^48,49^. Additionally, estradiol has been shown to be neuroprotective from stroke in young female mice^50–52^. This suggests that estradiol’s effect on neutrophil phenotype may underline the results observed in this study. Whether estradiol promotes the infiltration of immature neutrophils to improve stroke recovery remains to be determined.

## CONCLUSION

This study has some limitations. How neutrophil depletion effected other immune cells in the brain was not determined. It is possible that the absence of neutrophils would change the phenotype of microglia and their contribution to injury. Additionally, the mechanism by which female neutrophils contribute to recovery was not identified here and will need to be explored further by future studies.

In conclusion, our findings demonstrate that neutrophils have sex-dependent contributions to stroke recovery, functioning as mediators of both secondary injury and neuroprotection. Female mice are protected from stroke injury, and this protection is dependent on neutrophil infiltration, indicating a neuroprotective role. In male mice neutrophils contribute to injury due to a pro-inflammatory phenotype. These findings provide evidence of the nuanced role neutrophils play in brain injury.

## ACKNOWLEDGEMENTS

We would like to thank Clara Woods from the Coulibaly lab for the management of the mouse colony and Terri Poling for training on the behavior paradigms.

## SUPPLEMENTARY FIGURES

**Supplementary figure 1:**
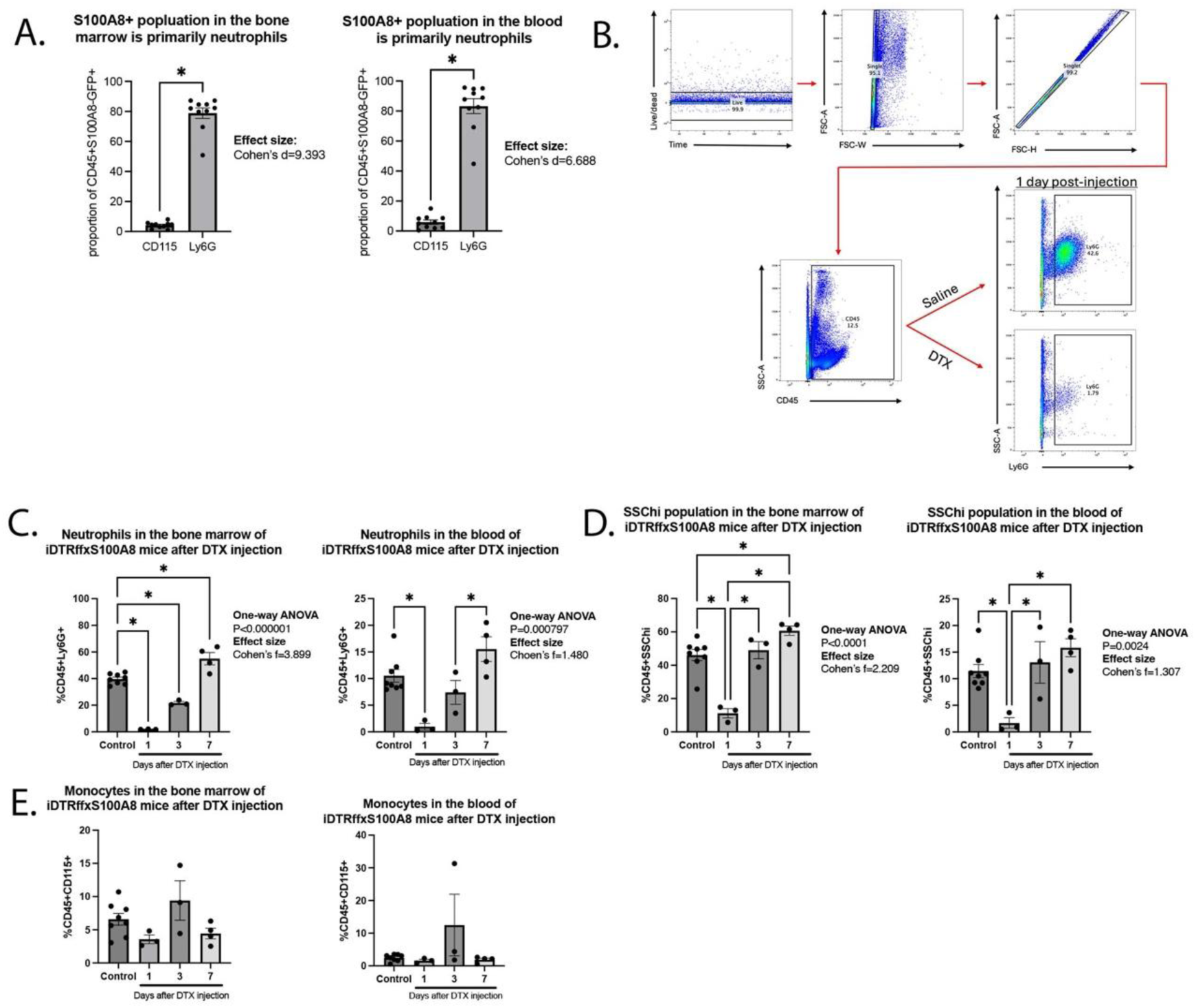
DTX depletes neutrophils from iDTRffxS100A8 mice. (A) Flow cytometric analysis of the proportion of Ly6G+ and CD115+ cells that are positive for S100A8-GFP in the blood and bone marrow. (B) Representative gating scheme selecting for cells that are live, singlet, CD45+, and Ly6G+. Depicts the results from the bone marrow of an iDTRffxS100A8 mouse intraperitoneally injected with either saline or DTX. (C) The proportion of Ly6G+ cells in the blood and bone marrow of iDTRffxS100A8 mice 1, 3, and 7 days post-injection with DTX. (D) The proportion of SSChi cells post-injection with DTX. (E) The proportion of CD115+ cells post-injection with DTX. Control group for figures C-E are a combination of mice that were saline injected or received no injection. Data displayed as the mean ±SEM. Each dot is a single mouse. *, P<0.05. DTX=diphtheria toxin.

**Supplementary figure 2:**
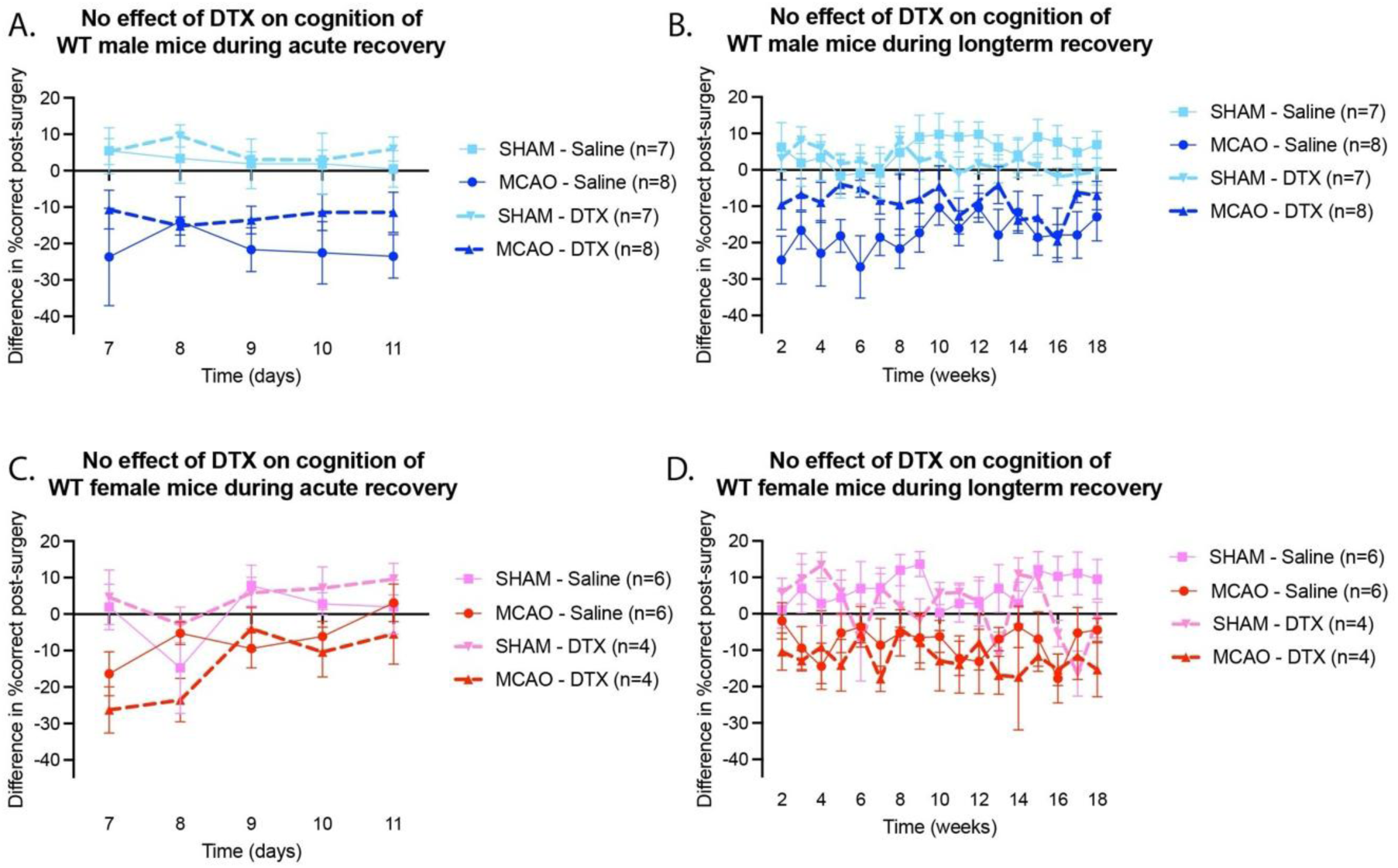
Injection of DTX alone does not impact cognitive recovery from stroke. (A) Daily performance on the VD task of male mice that were injected with either saline or DTX 1 day prior to surgery at days 7-11 after a MCAO or sham surgery. Data presented is the percent of trials a mouse got correct that day subtracted from their average percent correct from the three weekly maintenance VD assessments before surgery. (B) Weekly VD performance of male mice from weeks 2-18 post-surgery. (C) Daily VD performance of female mice from days 7-11 post-surgery. (D) Weekly VD performance of female mice from weeks 2-18 post-surgery. Data displayed as the mean ±SEM. VD=visual discrimination, DTX=diphtheria toxin.

**Supplementary figure 3:**
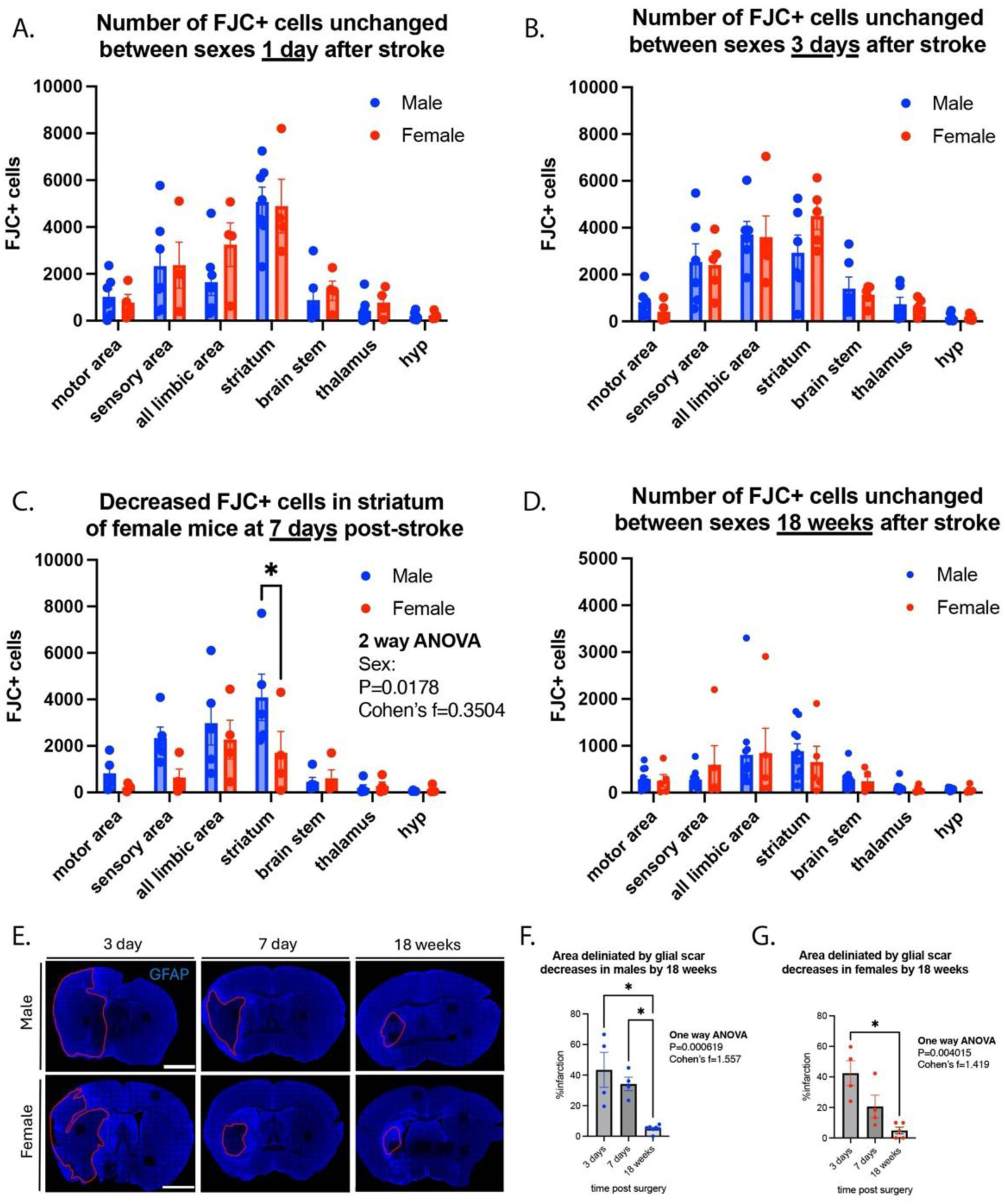
Assessment of injury in the brain of both sexes after stroke surgery. (A) Quantification for the number of FJC+ cells in each region of the brain in male and female mice at 1 day, (B) 3 days, (C) 7 days, (D) and 18 weeks after MCAO surgery. (E) 20x slide scanner images of male and female coronal brain sections stained for GFAP at 3 days, 7 days, and 18 weeks after MCAO surgery. Red line is a manual trace of the area delineated by GFAP+ cells. White scale bar=2mm. (F) Proportion of ipsilateral hemisphere that is delineated by GFAP+ cells in male and (G) female mice 1 day, 3days, and 7 days after a MCAO surgery. Data displayed as the mean ±SEM. Each dot is a single mouse. *, P<0.05. FJC=FluoroJade C.

**Supplementary figure 4:**
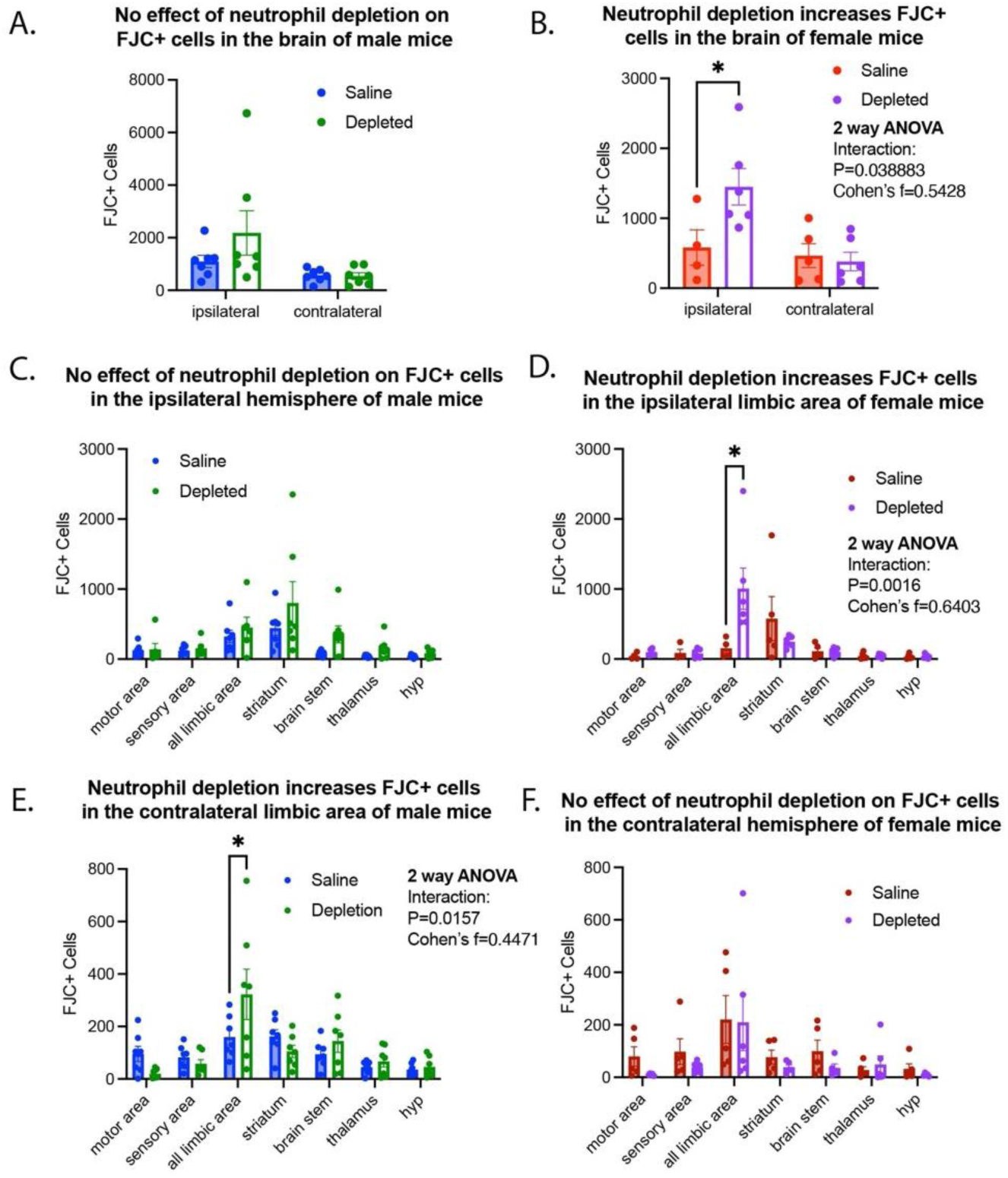
Removal of neutrophils from female mice before surgery increases neurodegeneration. (A) Quantification of the number of FJC+ cells in the ipsilateral and contralateral hemispheres of saline injected or neutrophil depleted male mice 18 weeks after MCAO surgery. (B) Number of FJC+ cells in the hemispheres of female mice. (C) Quantification of the number of FJC+ cells in each region of the ipsilateral and (D) contralateral hemispheres of the brains of saline injected or neutrophil depleted male mice 18 weeks after MCAO surgery. (F) The number of FJC+ cells in each region of the ipsilateral and (G) contralateral hemispheres of female mice. Data displayed as the mean ±SEM. Each dot is a single mouse. *, P<0.05. FJC=FluoroJade C.

